# *Treponema pedicariei* sp. nov., a spirochete isolated from bovine digital dermatitis

**DOI:** 10.64898/2026.12.28.777222

**Authors:** Hector M. Espiritu, Edeneil Jerome Valete, Seokwon Kwon, Kichan Lee, Lovelia L. Mamuad, Myunghwan Jung, Sujeong Jin, Sangsuk Lee, Yongil Cho

## Abstract

Bovine digital dermatitis (BDD) is an infectious hoof disease characterized by ulcerative lesions and is a leading cause of lameness in cattle. BDD is a polybacterial disease strongly associated with an overabundance of *Treponema* species. In this study, we describe a novel spirochete, designated strain HNW1^T^, isolated from BDD lesions of dairy cattle in South Korea. Morphological analysis via field-emission scanning electron microscopy revealed that strain HNW1^T^ was smaller than previously characterized BDD-associated *Treponema* spp. The API ZYM enzymatic profile of HNW1^T^ most closely resembled that of *Treponema socranskii* subsp. *socranskii*. Phylogenetic analysis based on 16S rRNA gene sequences demonstrated that strain HNW1^T^ was closely related to OMZ797-associated sequences and clustered with *Treponema maltophilum*, *Treponema lecithinolyticum*, and *Treponema brennaborense*. The complete genome of strain HNW1^T^ consisted of 2,809,884 bp, with a DNA G+C content of 44.5% and 2,624 predicted genes. Average nucleotide identity (ANI) analysis showed values of 74.7%, 72.7%, and 68.7% between strain HNW1^T^ and *T. maltophilum*, *T. lecithinolyticum*, and *T. brennaborense*, respectively, all of which were well below the accepted species-level threshold. Based on its morphological, biochemical, phylogenetic, and genomic characteristics, strain HNW1^T^ represents a novel species within the genus *Treponema*, for which the name *Treponema pedicariei* sp. nov. is proposed. The type strain is HNW1^T^ (= KCTC 25966^T^ = JCM 37602^T^). The genome and 16S rRNA gene sequences have been deposited in GenBank under accession numbers CP144459 and PV565512, respectively.

## Introduction

The genus *Treponema* comprises microaerophilic to strictly anaerobic, diderm microorganisms classified as Gram-negative-type bacteria. These organisms exhibit high motility mediated by periplasmic flagella, while their helical morphology facilitates movement through viscous environments [1]. These characteristics allow treponemes to colonize diverse ecological niches as free-living organisms, host-associated commensals, or human/animal pathogens. In healthy hosts, nonpathogenic treponemes inhabit the oral cavities and intestinal tracts of certain insects and mammals, whereas pathogenic treponemes are linked to diseases, such as syphilis, periodontitis, and digital dermatitis. Mutualistic interactions are most clearly established in termite gut-associated treponemes [1]. Based on the List of Prokaryotic Names with Standing in Nomenclature (LPSN), the genus *Treponema* currently includes 57 child taxa, of which only 30 currently possess names with standing in nomenclature [2].

Digital dermatitis (DD) is a major disease affecting hooved animals and strongly associated with members of the genus *Treponema* [3–12]. Bovine digital dermatitis (BDD) is a major infectious hoof disease in cattle associated with lameness that carries considerable veterinary, welfare, and economic consequences [9, 13]. BDD is characterized by inflammatory ulcerative lesions of the hoof skin [14]. Previous studies have suggested that disruption of the normal hoof skin microbiota, driven by an overabundance of specific microorganisms, results in a shift in bacterial community structure that promotes lesion development [3, 4, 7, 12, 15–18]. High-throughput sequencing analysis has further clarified the BDD pathobiome, demonstrating that several *Treponema* species act as opportunistic pathogens and dominate the bacterial community within BDD lesions [3, 4, 7, 12, 15, 16]. Consequently, BDD is considered a unique polybacterial disease with a complex polytreponemal etiology [9]. Despite extensive molecular evidence implicating *Treponema* species in BDD, very few treponemal phylotypes have been successfully isolated and characterized from BDD since it was first reported in 1974 owing to the fastidious nature of the involved treponemes. To date, only four *Treponema* species associated with BDD have been cultured and characterized. Among these, only *T. brennaborense* has been exclusively isolated from BDD lesions [19, 20]. In contrast, the other three species, considered prominent BDD-associated *Treponema* species, have been isolated from diverse host niches and disease conditions; for example, *T. phagedenis* was first recovered from the human genital tract in association with syphilitic phagedenic lesions [21, 22]. *Treponema medium* was isolated from human subgingival dental plaque [23], while *T. pedis*, originally isolated from BDD [24, 25], was subsequently recovered from pigs with ear necrosis [26, 27]. Similarly, the bacterial etiology of related diseases in other ungulates, including ovine DD [3] and equine hoof canker, closely resembles that of BDD [28]. These observations highlight the opportunistic nature of *Treponema* spp. in colonizing diseased tissue niches across diverse hosts.

Although several prominent BDD-associated *Treponema* species have been isolated, experimental infection studies using individual isolates remain limited, thereby restricting the ability to define the specific contribution of each taxon to lesion development and host–pathogen interactions. One possible explanation for BDD progression is that disease development depends on cooperative interactions among multiple treponemal species rather than the activity of a single pathogen. Consistent with this view, molecular studies have identified substantial treponemal diversity within BDD lesions, including up to 20 *Treponema* taxa or phylotypes representing both recognized species and uncultivated lineages [5, 29, 30]. These findings indicate that the pathogenesis of BDD within its complex pathobiome remains poorly understood. Consequently, isolating and characterizing additional lesion-associated treponemes are essential for improving our understanding of the etiopathology of this disease.

In this study, strain HNW1^T^ was isolated from a BDD lesion in a dairy cow in the Republic of Korea and characterized using morphological, biochemical, phylogenetic, and genomic approaches to determine its taxonomic position within the genus *Treponema*.

### Isolation of strain HNW1^T^

Macerated and thoroughly cleaned BDD lesions obtained from dairy cows were initially enriched in oral *Treponema* enrichment broth (OTEB) supplemented with 5% fetal bovine serum (FBS), a volatile fatty acid mixture, and antibiotics (5 µg/L of rifampicin and enrofloxacin). Cultures were incubated at 37 °C for 2–5 days under anaerobic conditions. Following confirmation of viable spirochetes by dark-field microscopy, enrichment cultures were subcultured onto fastidious anaerobic agar supplemented with 5% defibrinated sheep blood and the same additives used in the broth culture. After 7 days of anaerobic incubation, colonies that had penetrated the agar surface were collected and subsequently re-cultured in supplemented OTEB. At this point, dark-field microscopy of the resulting broth cultures revealed two distinct spirochete morphotypes despite the prior selection of isolated subsurface colonies. One morphotype consisted of larger cells, whereas the second consisted of smaller and more motile spirochetes. Based on comparison with previously identified *Treponema* isolates, the larger morphotype appeared consistent with *T. phagedenis* and was not specifically targeted for further isolation. Conversely, the smaller and more motile morphotype appeared distinct from previously obtained isolates and was prioritized for further investigation.

Several isolation attempts were performed to separate the two morphotypes. The smaller morphotype was separated by brief centrifugation of 1,000 µL OTEB culture at 8,000 rpm for 20 s. Dark-field microscopy of the supernatant demonstrated that the smaller spirochetes remained, whereas the larger morphotype was substantially reduced. The supernatant was then passed through a sterile 0.2 µm syringe filter for passive filtration, allowed to settle in microcentrifuge tubes for 1 min, and used to inoculate OTEB, oral *Treponema* isolate (OTI), and cooked meat medium (CMM). Morphotype composition in each culture medium was evaluated by dark-field microscopy prior to further processing. Under these conditions, no growth was observed in OTI medium, whereas both morphotypes persisted in OTEB culture. After 5 days of incubation in CMM, only the smaller spirochete morphotype was detected, although motility was weak, and the larger morphotype was no longer observed. The CMM culture was subsequently transferred to a solidified new oral spirochete (NOS) medium for final purification. NOS medium was incorporated at this stage because of its reported suitability for oral spirochete isolation. An isolate recovered on NOS was designated strain HNW1^T^ and selected for further characterization. After purification, strain HNW1^T^ was maintained in NOS broth at 37 °C for 72 h and stored in 20% glycerol at −80 °C.

The growth of strain HNW1^T^ was evaluated in NOS broth at 37 °C under anaerobic conditions by measuring optical density at 630 nm (OD_630_). A revived NOS culture was subcultured into fresh NOS broth, and OD_630_ values were recorded on days 1, 2, 3, 5, 7, and 9 using three replicate cultures per time point. Uninoculated NOS broth served as a negative control. OD_630_ markedly increased between days 2 and 3, followed by a smaller increase until day 5. Maximum OD_630_ values were observed between days 5 and 9, with no further increase after day 5, thereby indicating that strain HNW1^T^ had reached a plateau phase under the tested conditions. One-way ANOVA followed by Tukey’s multiple-comparison test demonstrated significant differences among observation time points (Supplementary Fig. S1). Different letters in Supplementary Figure S1 indicate statistically significant differences between time points (P < 0.05).

### Morphological characterization of strain HNW1**^T^**

The bacterial morphology of strain HNW1^T^ was analyzed using field-emission scanning electron microscopy (FESEM; Sigma 500 FE-SEM, Zeiss, Oberkochen, Germany) at Cheonnam National University, Yeosu Campus, following a previously described standardized sample preparation protocol [31]. Bacterial cells from a 7-day broth culture were washed with phosphate-buffered saline (PBS) and pre-fixed with 2.5% glutaraldehyde for 4 h at 4 °C. Post-fixation was performed using 1% osmium tetroxide for 2 h at 4 °C in the dark. The samples were thoroughly washed with PBS and dehydrated through a graded ethanol series (30–99%), with air-drying performed after each step. Dehydrated samples were mounted on metal stubs and coated with Pt at 10 mA for 1 min prior to imaging.

Representative FESEM images of strain HNW1^T^ are presented in Figure 1A–F. Figure 1A shows a dense cluster of cells, whereas Figure 1B presents a representative single spirochetal cell. Figure 1C shows adjacent spirochetal filaments, with green arrows indicating regions of apparent narrowing or discontinuity between filaments. FESEM measurements demonstrated that cells were 3.5–5.5 µm in length and approximately 0.15 µm in width, with two to five helical coils per cell. Some cells exhibited a comparatively loose helical morphology (Fig. 1B, C). In addition, atypical rounded structures were observed in Figure 1D, including protruding bleb-like or granule-like structures (Fig. 1D, red arrows) and surrounding amorphous or mucoid material (Fig. 1D, yellow arrow). Densely coiled structures involving what appeared to be multiple spirochetal cells are shown in Figures 1E and 1F.

**Figure 1.**
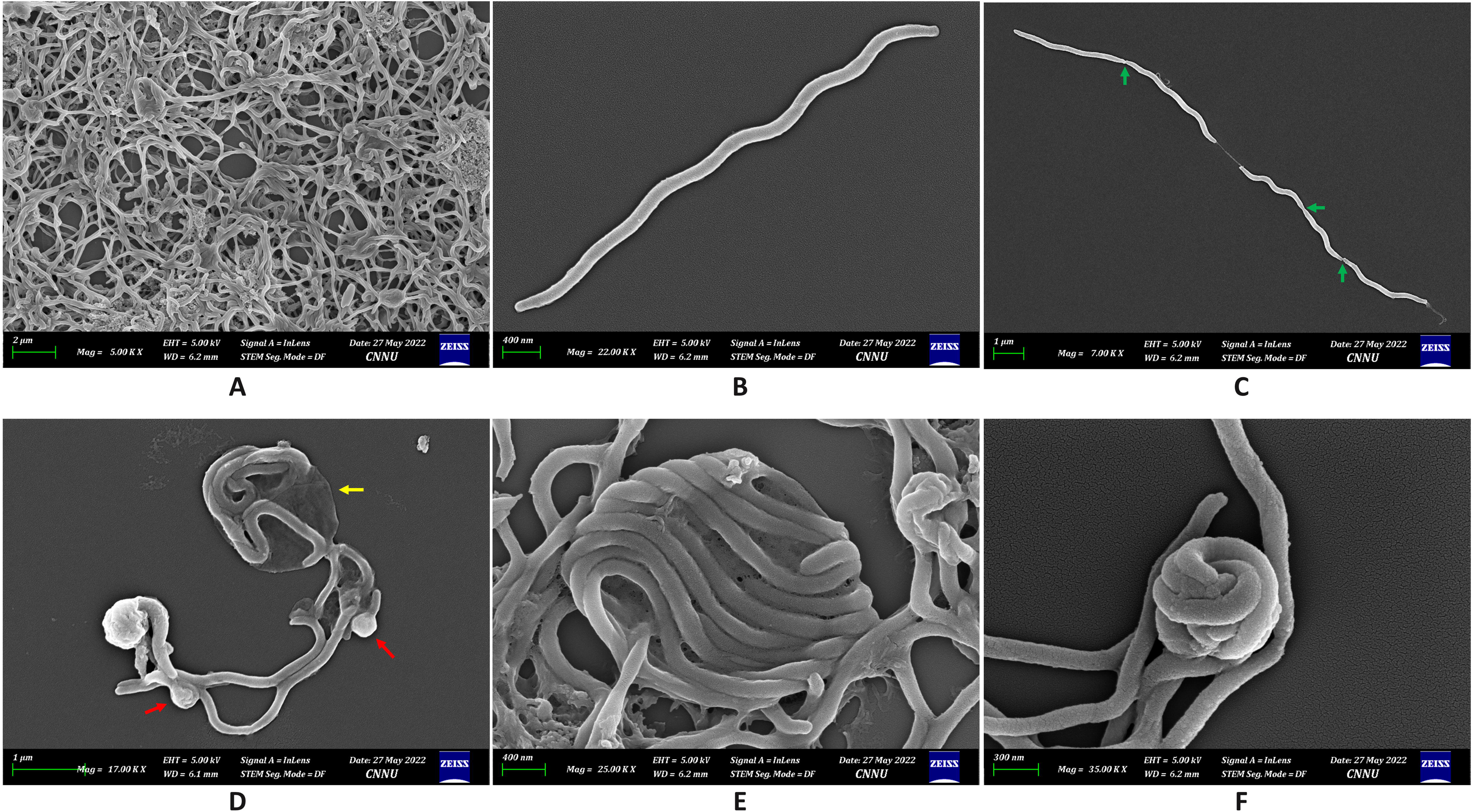
Field-emission scanning electron micrographs of strain HNW1^T^. (A) Dense aggregation of cells. (B) Representative single spirochetal cell. (C) Adjacent spirochetal filaments; green arrows indicate regions of apparent narrowing or discontinuity between filaments. (D) Atypical rounded structure with associated amorphous material (yellow arrow) and bleb-like or granule-like protrusions (red arrows). (E, F) Densely coiled structures involving one or more spirochetal cells.

### Enzyme activity profile of strain HNW1**^T^**

Enzyme activity was evaluated using the API ZYM test system (BioMérieux, France) according to the manufacturer’s instructions. Briefly, cells from broth cultures were harvested, washed, and suspended prior to inoculation of the test strips. The strips were incubated anaerobically at 37 °C for 4 h, after which reactions were recorded according to the manufacturer’s guidelines. Neither NOS nor MTGE medium was directly added to the API ZYM strips.

The results are summarized in Supplementary Table S1. Strain HNW1^T^ showed positive reactions for only four substrates: alkaline phosphatase, esterase, acid phosphatase, and naphthol-AS-BI-phosphohydrolase. The enzymatic activity profile of strain HNW1^T^ most closely resembled that of *T. socranskii* subsp. *socranskii* ATCC 35536□.

### 16S rRNA gene sequence analyses of strain HNW1**^T^**

Genomic DNA was extracted from broth cultures of strain HNW1^T^ using the QIAamp DNA Mini Kit (Qiagen, Hilden, Germany) according to the manufacturer’s instructions. The 16S rRNA gene was amplified using the universal bacterial primers 27F and 1492R [32], followed by bidirectional Sanger sequencing using an ABI 3730xl DNA analyzer. Sequence chromatograms were assembled and inspected using DNA Baser Sequence Assembler, and the resulting consensus sequence was analyzed using NCBI BLASTn [33].

For comparative 16S rRNA gene analysis, closely related public sequences were identified using BLASTn. Additional 16S rRNA gene sequences from recognized *Treponema* species and selected related taxa were manually curated. Standalone 16S rRNA gene accessions were preferentially included; when unavailable, a representative 16S rRNA gene copy was extracted from annotated GenBank-format genome files. The final dataset comprised 35 taxa and 1,315 aligned nucleotide sites following alignment with MAFFT [34] and subsequent manual inspection in MEGA12 [35]. The best-fit substitution model, selected using ModelFinder in IQ-TREE based on the Bayesian information criterion, was TN+F+I+G4 [36]. Maximum-likelihood phylogenetic inference was performed in IQ-TREE [37] using 1,000 ultrafast bootstrap [38] and 1,000 SH-aLRT replicates [39]. The phylogenetic tree was rooted using *Spirochaeta thermophila*. Taxa and accession numbers used in the analysis are provided in Supplementary Table S4.

The assembled 16S rRNA gene sequence of strain HNW1^T^ was 1,406 bp in length and deposited in GenBank under accession number PV565512. BLASTn analysis revealed that the closest publicly available sequences were uncharacterized *Treponema* taxa, specifically canine oral taxon 356, feline oral taxon 212, and *Treponema* sp. OMZ839/OMZ797, with sequence identities of 99.9%, 98.9%, and 98.7%, respectively. A BDD-associated *Treponema* sequence also showed 100% identity over a shorter aligned region with 92% query coverage. Among recognized species, the closest match was *T. maltophilum*, with approximately 96.0–96.1% sequence identity. In the 16S rRNA gene phylogeny, strain HNW1^T^ clustered with *T. maltophilum*, *T. lecithinolyticum*, *T. brennaborense*, *Treponema* sp. OMZ839, and a BDD-associated *Treponema* sequence (Supplementary Fig. S2; Supplementary Table S2).

### Whole-genome sequencing, annotation, Average Nucleotide Identity (ANI) comparison, and phylogenomic analysis of strain HNW1**^T^**

For whole-genome sequencing, genomic DNA was extracted from broth cultures of strain HNW1^T^ as described above. Sequencing was performed using a hybrid PacBio Sequel and Illumina platform approach. PacBio DNA libraries were prepared as SMRTbell templates, whereas Illumina libraries were sequenced as 2 × 150 bp paired-end reads. PacBio reads were assembled de novo using the Microbial Assembly Application and subsequently polished with Illumina reads using Pilon [40]. Assembly validation included K-mer analysis, Illumina read mapping, and genome quality assessment using CheckM [41].

Genome sequence annotation was based on the NCBI Prokaryotic Genome Annotation Pipeline (PGAP) associated with the deposited genome record CP144459 [42]. Functional annotation was further evaluated using eggNOG-mapper/eggNOG and KEGG-based annotation approaches [43, 44].

The final genome assembly of strain HNW1^T^ consisted of a single circular chromosome of 2,809,884 bp with a DNA G+C content of 44.5% and approximately 100× genome coverage. The assembly comprised one contig and one scaffold. Genome quality assessment using CheckM v1.2.3 indicated 98.8% completeness and 0% contamination. The NCBI RefSeq PGAP annotation identified 2,624 genes, including 2,547 protein-coding genes, 46 tRNA genes, and 6 rRNA genes. General genomic and assembly properties of strain HNW1^T^ are summarized in Table 1. Genome organization and functional annotation are presented in Figure 2, including the circular genome map, COG category distribution, and selected annotated genomic features (Fig. 2A–C). Selected KEGG pathway annotations and KEGG Level 2 functional categories are shown in Supplementary Figures S4A and S4B, respectively.

**Table 1.** General properties of the complete genome sequence of strain HNW1^T^.

| **Property** | **Value** |
|---|---|
| Whole-genome accession no. | CP144459 |
| Assembly accession no. | GCF_050320395.1 / GCA_050320395.1 |
| 16S rRNA gene accession no. | PV565512 |
| Assembly level | Complete genome |
| Genome topology | Circular chromosome |
| Genome size (bp) | 2,809,884 |
| G+C content (%) | 44.5 |
| Genome coverage | 100× |
| Contigs/scaffolds | 1 / 1 |
| Total genes | 2,624 |
| Protein-coding genes | 2,547 |
| rRNA genes | 6 |
| tRNA genes | 46 |
| CheckM completeness (%) | 98.8 |
| CheckM contamination (%) | 0 |

**Figure 2.**
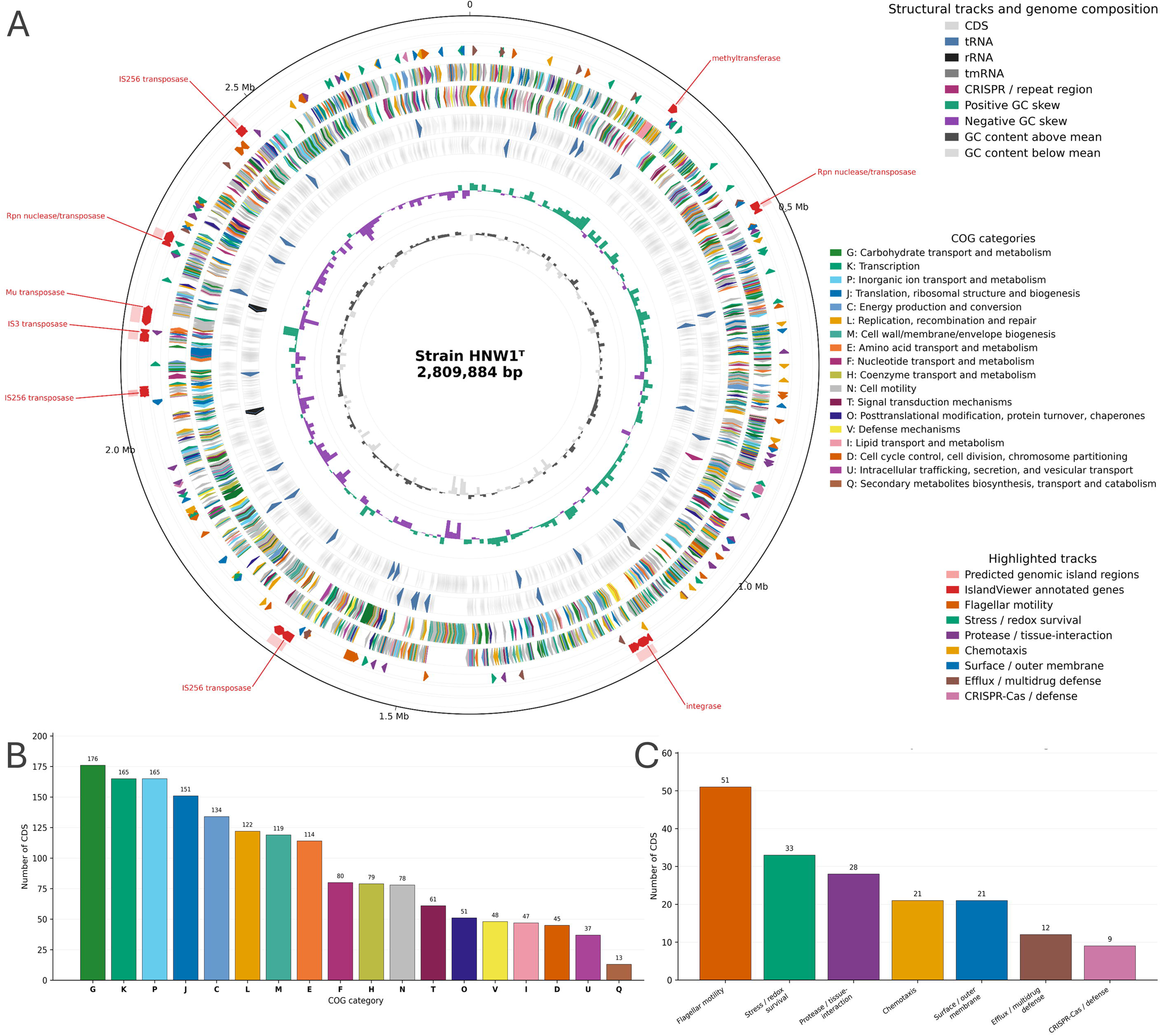
Genome organization and annotation-level functional features of strain HNW1^T^. (A) Circular genome map of the complete chromosome of strain HNW1^T^. From the innermost to outermost tracks, the map shows G+C skew, G+C content, structural genome annotations on the reverse and forward strands, eggNOG/COG-based functional annotations of predicted coding sequences, selected annotated genes with putative relevance to host-associated or stress-adaptive functions, and predicted genomic island regions. Labels on the outer tracks indicate selected annotated features identified from genome annotation. (B) Distribution of predicted protein-coding genes by COG functional category. (C) Selected annotated genomic features grouped by functional theme.

Average nucleotide identity (ANI) values were calculated using the OrthoANI Tool/OAT workflow [45]. Pairwise genome comparisons were performed between strain HNW1^T^ and representative *Treponema* and related taxa, and the resulting ANI values were compiled into a similarity matrix (Supplementary Table S3). For visualization, ANI values were converted into a distance matrix and clustered using partitioning around medoids (PAM; *k* = 6), followed by hierarchical clustering within PAM-defined groups. The ANI heatmap is presented in Supplementary Figure S3.

ANI analysis demonstrated that strain HNW1^T^ was clearly separated from representative recognized *Treponema* species. The highest ANI values were observed with *T. maltophilum* ATCC 51939□ (74.7%), *T. lecithinolyticum* ATCC 700332□ (72.7%), and *T. brennaborense* DSM 12168□ (68.7%). Lower ANI values were observed for other BDD-associated or related treponemes, including *T. medium* ATCC 700293□ (67.2%), *T. pedis* TA4□ (66.6%), and *T. phagedenis* B43.1□ (66.0%). These values were substantially below the accepted prokaryotic species-level ANI threshold of approximately 95–96%, supporting the genomic distinctiveness of strain HNW1^T^.

To complement the ANI comparison and single-gene 16S rRNA gene analysis, a genome-based core multilocus sequence typing (MLST) phylogeny was inferred using conserved single-copy coding sequences. NCBI-distributed annotated genome assemblies or coding sequence files from strain HNW1^T^ and representative *Treponema* genomes were analyzed using OrthoFinder [46] to identify orthologous loci. Sixty conserved single-copy loci were selected, individually aligned using MAFFT, manually inspected, trimmed, and concatenated into a nucleotide supermatrix. The final concatenated core MLST alignment comprised 29 taxa and 52,775 nucleotide sites. Maximum-likelihood phylogenetic inference was performed in IQ-TREE using the same model-selection and branch-support framework described above for the 16S rRNA gene analysis. The best-fit model for the core MLST alignment was GTR+I+R4. The phylogeny was rooted using *Gracilinema caldarium* and visualized in R using the ape package [47]. The core gene MLST loci used for the concatenated analysis are listed in Supplementary Table S5.

The concatenated core MLST phylogeny further supported genome-level separation indicated by ANI analysis. Strain HNW1^T^ formed a distinct lineage separate from recognized *Treponema* species included in the analysis (Fig. 3). Together, the low ANI values and core MLST placement support the recognition of strain HNW1^T^ as a genomically distinct species.

**Figure 3.**
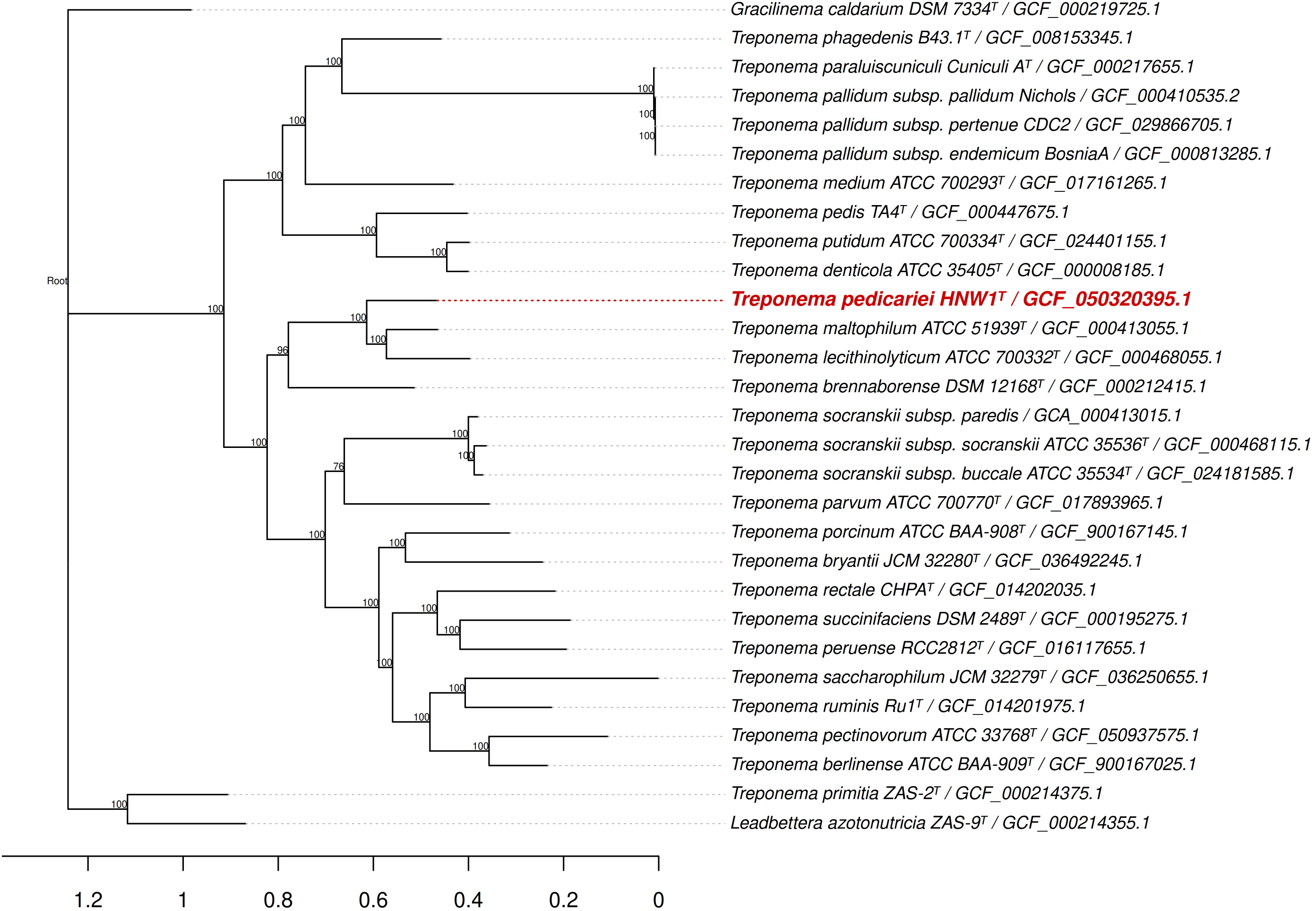
Core-gene MLST phylogeny of strain HNW1^T^ and representative *Treponema* species. Maximum-likelihood tree based on 60 conserved single-copy core-gene loci. Branch support values are shown at the nodes.

Functional annotation provided additional descriptive genomic context for strain HNW1^T^. COG and KEGG analyses assigned predicted proteins to categories related to metabolism, membrane transport, signal transduction, cell motility, genetic information processing, stress- or defense-associated functions, and selected transport- or secretion-related pathways (Fig. 2B and 2C; Supplementary Figure S4). These annotations were interpreted as genome-level functional predictions and not as evidence of pathway completeness or experimentally confirmed activity. The complete genome sequence was deposited in GenBank under accession number CP144459.

## Discussion

BDD is a polymicrobial hoof disease in which *Treponema* spp. are consistently associated with lesions [13]. Molecular studies have further shown that the treponemal diversity in BDD lesions exceeds that currently represented by formally named and cultured taxa [5, 29, 30]. In this context, the recovery of strain HNW1^T^ from a BDD lesion expands the cultured treponemal diversity associated with this disease and provides a defined isolate for comparative analyses with previously characterized BDD-associated treponemes.

The isolation of strain HNW1^T^ involved an initial enrichment culture containing multiple spirochete morphotypes; however, subsequent purification yielded a stable isolate with a consistent morphology distinct from the original mixed culture. This stability was confirmed across phenotypic characterization, 16S rRNA gene sequencing, and whole-genome analyses, supporting its designation as a distinct lineage rather than a derivative variant of the initial enrichment.

Phenotypically, strain HNW1^T^ differs from previously characterized BDD-associated *Treponema* species. The cells are small with two to five helical coils, distinguishing HNW1^T^ from other purified BDD-associated species, including *T. pedis* [24] and *T. phagedenis* [22]. The atypical structures observed by FESEM may indicate pleomorphic forms of strain HNW1^T^. Similar rounded or spherical morphologies have been reported in other spirochetes, including oral treponemes, *Brachyspira*, and *Borrelia*, often under in vitro conditions, including aging cultures, antibiotic exposure, caramelized media, altered culture conditions, or serum-induced stress [48–52]. In this context, the rounded structures observed in Figure 1D may correspond to membrane-associated rounded forms with bleb-like protrusions, whereas the densely coiled structures in Figure 1E and 1F may reflect compact coiling or entanglement of one or more spirochetal cells. However, the mechanisms underlying these atypical, rounded, and densely coiled structures in strain HNW1^T^ remain unresolved, as their formation was not experimentally investigated in this study. In addition, because these observations were based solely on FESEM, definitive ultrastructural characterization was not possible. The restricted API ZYM profile provides additional phenotypic differentiation. Although this profile may indicate a relatively limited or specialized metabolic capacity, its implications for host interaction or polymicrobial adaptation within polymicrobial lesions remain unclear and require further validation.

Based on 16S rRNA gene sequence analysis, strain HNW1^T^ was assigned to a host-associated lineage within the genus *Treponema*. The 16S rRNA gene sequence (1,406 bp) showed closest BLASTn similarity to uncharacterized *Treponema* sequences, including a record annotated as *Treponema* sp. OMZ839, linked in public strain databases to strain OMZ797. The nearest recognized species was *T. maltophilum* with 96.0% sequence identity. In phylogenetic reconstructions, strain HNW1^T^ clustered with *T. maltophilum*, *T. lecithinolyticum*, and *T. brennaborense*, supporting its placement among host-associated treponemes; however, 16S rRNA gene data alone are inadequate for species-level assignment. The relationship with OMZ797-associated sequences is also notable because related sequences have been detected in canine and feline oral microbiomes, indicating that unresolved treponemal lineages may be distributed across multiple mammalian niches [53, 54]. This broader ecological pattern aligns with the opportunistic niche distribution already recognized for several BDD-associated *Treponema* species, some of which have also been reported in non-BDD host sites. Nevertheless, the ecological relationship among these OMZ797-associated lineages and strain HNW1^T^ cannot be resolved solely based on 16S rRNA gene data.

The strongest evidence supporting strain HNW1^T^ as a novel species derives from whole-genome analysis. Strain HNW1^T^ consists of a single circular genome of 2,809,884 bp with a G+C content of 44.5%. Broad ANI comparisons indicated that HNW1^T^ was clearly separated from representative recognized *Treponema* species, with the closest values observed for *T. maltophilum* ATCC 51939□, *T. lecithinolyticum* ATCC 700332□, and *T. brennaborense* DSM 12168□ all far below the accepted species-level ANI threshold [55]. The concatenated core MLST tree further resolved HNW1^T^ as a distinct lineage separated from recognized *Treponema* species. These findings indicate that the 16S rRNA gene and genome-scale analyses are complementary: the 16S rRNA gene data establish the broader phylogenetic placement of HNW1^T^, whereas ANI and core MLST offer the necessary resolution to distinguish it from recognized species.

Genome annotation provides a biological context for strain HNW1^T^. The genome encodes 2,547 protein-coding, 46 tRNA, and 6 rRNA genes, with functional categories related to cell wall or membrane biogenesis, motility, defense mechanisms, carbohydrate metabolism, and stress response. These features are consistent with survival in a host-associated lesion environment; however, they do not independently confirm virulence, immune evasion, or active adaptation in BDD lesions. Therefore, the annotation is best viewed as descriptive and hypothesis-generating rather than as direct evidence of pathogenic function. The substantial proportion of genes with unknown function also indicates that HNW1^T^ may possess lineage-specific features that remain uncharacterized.

Overall, the purification outcome, phenotypic profile, 16S rRNA gene analysis, phylogenomic placement, ANI values, and genome annotation support the recognition of strain HNW1^T^ as a novel species within the genus *Treponema*.

### Description of *Treponema pedicariei* sp. nov

*Treponema pedicariei* (pe.di.ca.ri.e’i. L. masc. n. *pes*, foot; L. fem. n. *caries*, decay, rot; N.L. gen. n. *pedicariei*, of foot rot).

Cells are motile spirochetes measuring 3.5–5.5 µm in length and approximately 0.15 µm in width and exhibit two to five helical coils. Gram staining was attempted; however, the cells stained weakly and did not yield a reliable diagnostic Gram-stain reaction. Atypically rounded and densely coiled structures were occasionally observed using FESEM; however, their exact nature could not be determined with certainty. Under the conditions used in this study, strain HNW1^T^ was cultivated in NOS broth at 37 °C under anaerobic conditions. Colonies were small, poorly defined, and punctiform, and both colonies and cell pellets appeared yellowish in color. API ZYM analysis revealed positive reactions for alkaline phosphatase, esterase, acid phosphatase, and naphthol-AS-BI-phosphohydrolase activities.

The complete genome comprised 2,809,884 bp, with a G+C content of 44.5%. It contained 2,624 total genes, including 2,547 protein-coding, 46 tRNA, and 6 rRNA genes. The 16S rRNA gene and complete genome sequences of strain HNW1^T^ were deposited in GenBank under accession numbers PV565512 and CP144459, respectively.

The type strain, HNW1^T^ (= KCTC 25966^T^ = JCM 37602^T^), was isolated from a BDD lesion in dairy cattle in South Korea.

## Ethical statement

This study did not involve experimental procedures on live animals and therefore did not require approval from the Institutional Animal Care and Use Committee (IACUC). Lesion biopsies were obtained by a licensed veterinarian during routine hoof trimming and treatment of BDD on commercial dairy farms. Tissue removal was conducted solely for therapeutic purposes as part of clinical care, and no additional interventions were undertaken for research purposes. All procedures adhered to standard veterinary practices and complied with applicable national animal health and welfare regulations.

## Author Contributions

HME, LLM, and YIC were responsible for the study conceptualization and design. Experiments were carried out by HME, SKK, LLM, EJV, KCL, and JSJ. Data analysis was conducted by HME and EJV. Manuscript writing was completed by HME and EJV, with editing and revision by MHJ, SSL, and YIC. SSL and YIC supervised the research, and YIC secured funding for the project.

## Supplementary Tables

- **Supplementary Table S1.** API ZYM enzyme activity profile of strain HNW1^T^ compared with selected *Treponema* species.
- **Supplementary Table S2.** Closest 16S rRNA gene BLASTn matches to strain HNW1^T^.
- **Supplementary Table S3.** Average nucleotide identity matrix of strain HNW1^T^ and representative *Treponema* and related taxa.
- **Supplementary Table S4.** Taxa and accession numbers used for 16S rRNA gene phylogenetic analysis.
- **Supplementary Table S5.** Conserved single-copy core-gene loci used for concatenated core-gene MLST phylogenetic analysis.

## Supplementary Figures

- **Supplementary Figure S1.** Growth of strain HNW1^T^ in NOS broth at 37 °C under anaerobic conditions.
- **Supplementary Figure S2.** 16S rRNA gene maximum-likelihood phylogeny of strain HNW1^T^ and selected *Treponema* taxa.
- **Supplementary Figure S3.** Average nucleotide identity heatmap of strain HNW1^T^ and representative *Treponema* and related taxa.
- **Supplementary Figure S4.** KEGG-based functional annotation of strain HNW1^T^. (A) Selected KEGG pathway annotations. (B) KEGG Level 2 functional category distribution.

