## Supplementary Table S1 for "*Treponema pedicariei* sp. nov., a spirochete isolated from bovine digital dermatitis"

**Supplementary Table S1.** API ZYM enzyme activity profile of strain HNW1ᵀ compared with selected *Treponema* species.

| Species | Strain | 1 | 2 | 3 | 4 | 5 | 6 | 7 | 8 | 9 | 10 | 11 | 12 | 13 | 14 | 15 | 16 | 17 | 18 | 19 |
| --- | --- | --- | --- | --- | --- | --- | --- | --- | --- | --- | --- | --- | --- | --- | --- | --- | --- | --- | --- | --- |
| *Treponema* sp. | HNW1^Ta^ | + | + | – | – | – | – | – | – | – | + | + | – | – | – | – | – | – | – | – |
| *Treponema phagedenis* | KS1^a^ | + | + | + | – | – | – | – | – | – | + | + | – | + | + | – | – | + | – | – |
| *Treponema phagedenis* | B43.1^T^ | + | + | – | – | – | – | – | – | – | + | + | – | + | – | – | – | + | – | – |
| *Treponema pedis* | DSM 18691 ^T^ | – | + | + | – | – | – | – | + | + | + | – | – | – | – | – | – | – | – | – |
| *Treponema pedis* | GNW45^a^ | + | + | + | – | – | – | – | – | + | + | + | + | – | – | – | – | – | – | – |
| *Treponema peruense* | RCC812^T^ | + | – | – | – | – | – | – | – | – | + | + | – | + | – | + | – | – | – | – |
| *Treponema medium* | ATCC 700293^T^ | – | + | – | – | + | – | – | – | – | + | – | – | + | – | – | – | – | – | – |
| *Treponema rectale* | CHPA^T^ | – | + | – | – | – | – | – | – | – | – | – | + | + | – | – | – | – | – | – |
| *Treponema ruminis* | DSM 103462^T^ | – | – | + | – | + | – | – | – | – | – | – | – | + | – | – | + | – | – | – |
| *Treponema parvum* | ATCC 700770^T^ | + | + | + | – | – | – | – | – | – | + | + | – | – | + | – | – | – | – | – |
| *Treponema berlinense* | ATCC BAA909^T^ | – | – | – | – | – | – | – | – | – | + | + | – | – | – | – | – | – | – | – |
| *Treponema porcinum* | ATCC BAA908^T^ | – | + | – | – | – | – | – | – | – | + | + | – | – | – | + | – | – | – | – |
| *Treponema brennaborense* | DSM 12168^T^ | + | + | + | – | – | – | – | – | – | + | + | – | + | – | + | – | + | – | – |
| *Treponema pectinovorum* | ATCC 33768^T^ | – | + | + | – | – | – | – | – | – | + | + | – | – | – | – | – | – | – | – |
| *Treponema socranskii* | ATCC 35536^T^ | + | + | – | – | – | – | – | – | – | + | + | – | – | – | – | – | – | – | – |
| *Treponema maltophilum* | ATCC 51939^T^ | + | + | + | – | – | – | – | – | – | + | + | + | – | – | + | – | – | – | + |
| *Treponema amylovorum* | ATCC 700288^T^ | + | + | – | – | – | – | – | – | – | + | + | – | – | – | – | – | – | – | + |
| *Treponema denticola* | ATCC 35405^T^ | – | + | – | – | – | – | – | + | + | – | – | – | – | – | – | – | – | – | – |
| *Treponema putidum* | ATCC 700334^T^ | + | + | + | – | + | – | – | + | + | + | + | + | + | – | + | + | – | – | – |
| *Treponema lecithinolyticum* | ATCC 700332^T^ | + | + | + | – | – | – | – | – | – | + | + | – | + | + | – | – | + | – | + |

Enzymes tested: 1, alkaline phosphatase; 2, esterase (C4); 3, esterase lipase (C8); 4, lipase (C14); 5, leucine arylamidase; 6, valine arylamidase; 7, cystine arylamidase; 8, trypsin; 9, α-chymotrypsin; 10, acid phosphatase; 11, naphthol-AS-BI-phosphohydrolase; 12, α-galactosidase; 13, β-galactosidase; 14, β-glucuronidase; 15, α-glucosidase; 16, β-glucosidase; 17, N-acetyl-β-glucosaminidase; 18, α-mannosidase; 19, α-fucosidase. +, Positive reaction; −, negative reaction.

^T^Type strain

^a^This study
