## Supplementary Figures for "*Treponema pedicariei* sp. nov., a spirochete isolated from bovine digital dermatitis"

### Supplementary Figure S1

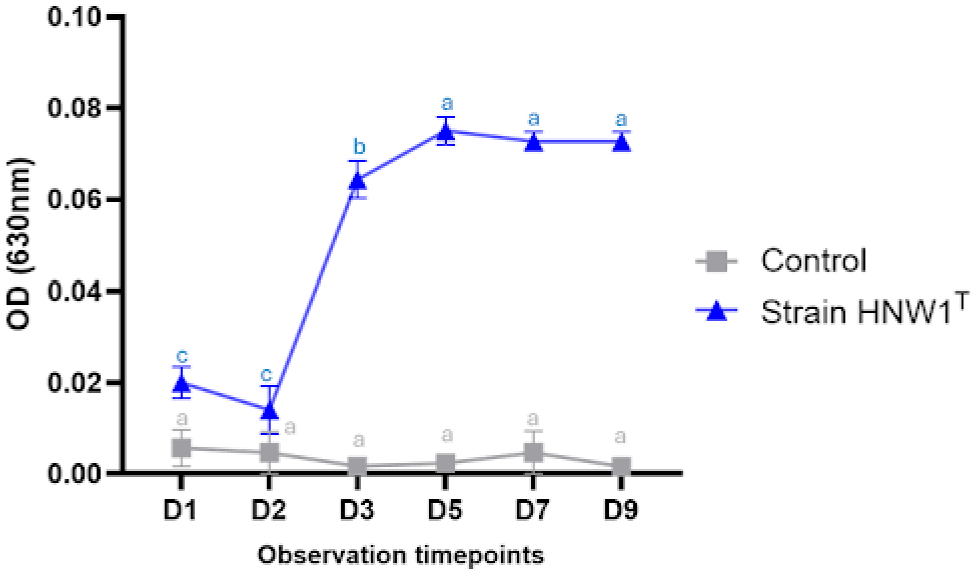

### Supplementary Figure S2

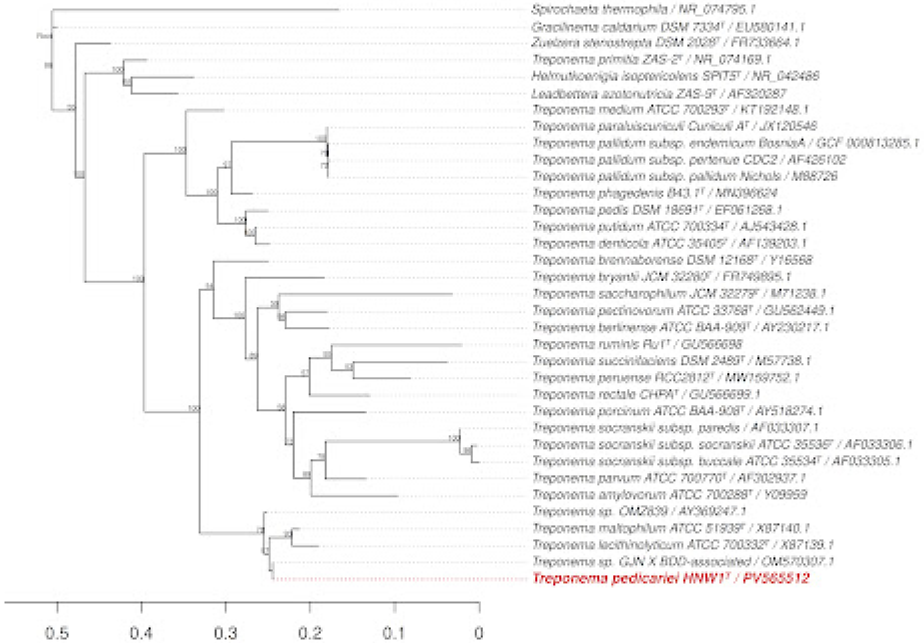

### Supplementary Figure S3

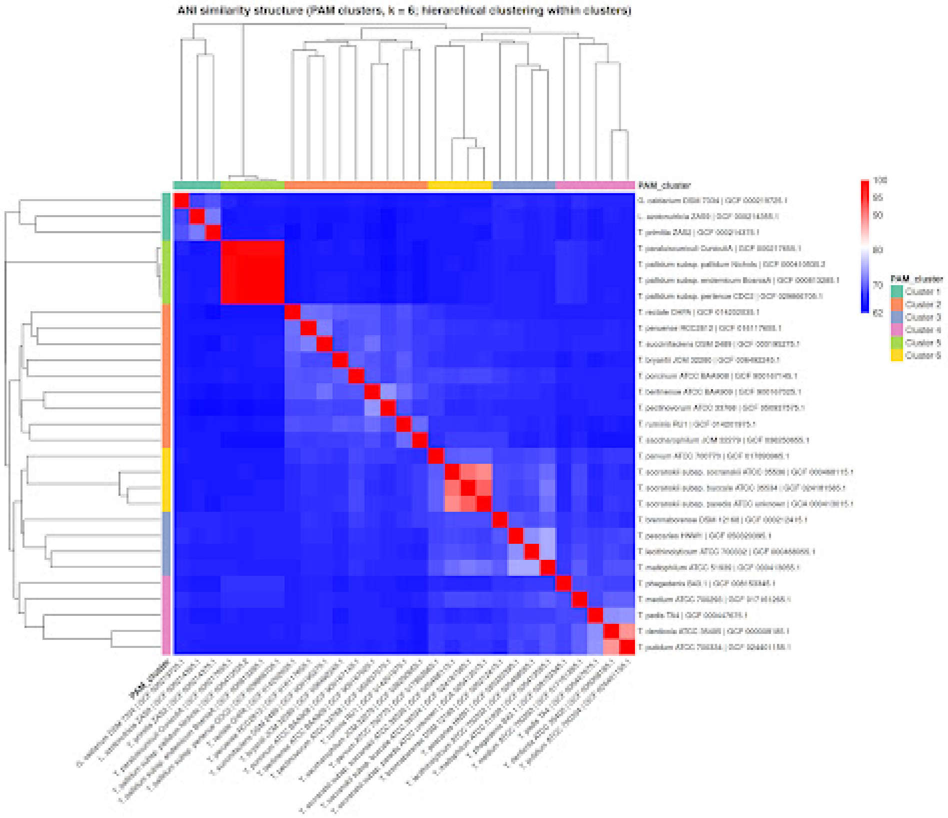

### Supplementary Figure S4

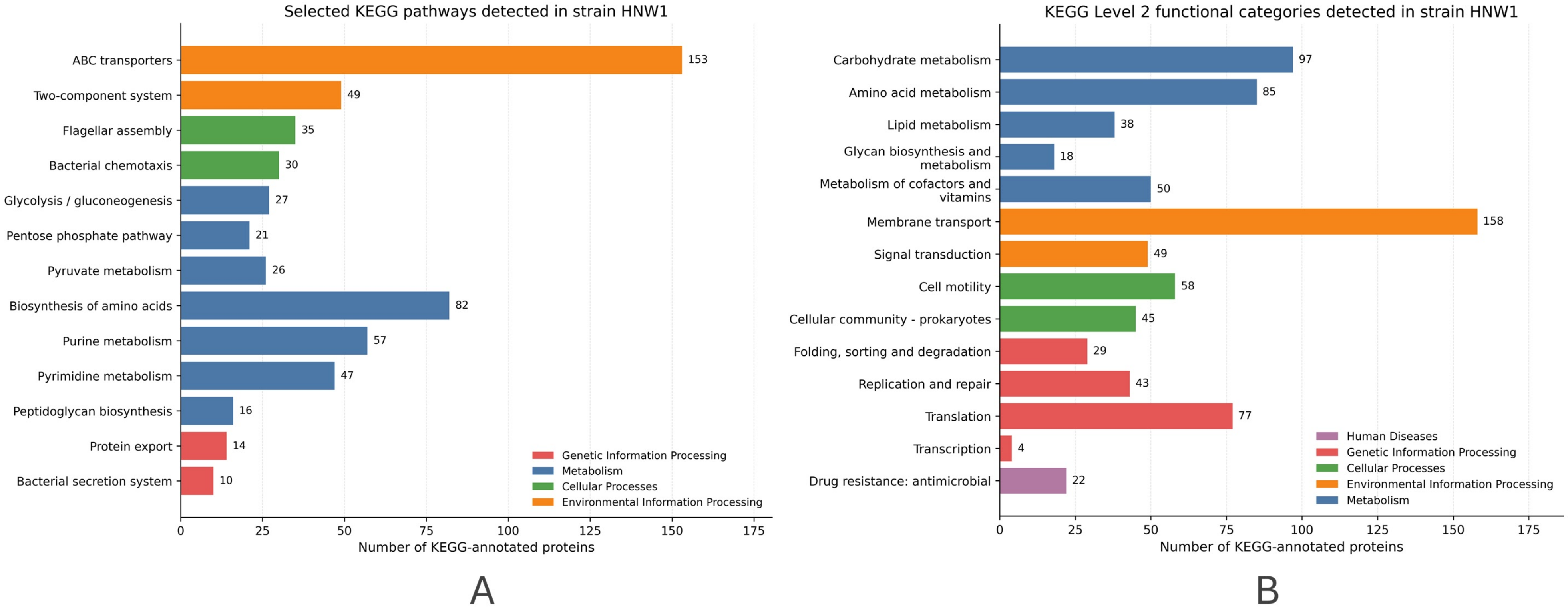
